# IL-1 promotes GM-CSF production by group 3 innate lymphoid cells

**DOI:** 10.64898/2026.12.07.770021

**Authors:** Arthi Shanmugavadivu, Katlynn Carter, Svenja Görges, Marie Oliver Metzig, Ilgiz A. Mufazalov, Matthias M. Gaida, Andreas Diefenbach, Ari Waisman, Tommy Regen

## Abstract

Over the past decade, group 3 innate lymphoid cells (ILC3s), identified by the expression of the transcription factor RORγt, have emerged as significant players in containing intestinal homeostasis and inflammation. Interleukin-1 (IL-1), encompassing both IL-1α and IL-1β, is a proinflammatory cytokine extensively studied in various autoimmune disorders like multiple sclerosis and inflammatory bowel disease. While the multifaceted role of IL-1 has been well established for T cells, its implications in the ontogenesis and functionality of their innate immune counterparts, including ILC3s remains to be fully understood. To address this, we used conditional gene targeting to abrogate the IL-1 signaling receptor specifically on ILC3s. Our study identifies IL-1 signaling as a major checkpoint on ILC3s for the production of the pro-inflammatory cytokine granulocyte-macrophage colony-stimulating factor (GM-CSF) under both steady-state and inflammatory conditions. At the same time, our data reveals that this IL-1/GM-CSF axis has no direct implications for the development of intestinal or neuroinflammation. Nevertheless, this strong dependence on IL-1 signalling has to be considered for future research involving ILC3-derived GM-CSF production.

## Introduction

Innate lymphoid cells (ILCs) maintain tissue homeostasis through immune surveillance and cytokine production [1]. Similar to helper T (Th) cells, ILCs can be categorized based on their cytokine and surface receptor expression, as well as their transcription factor profile: Group 1 (ILC1s and natural killer (NK) cells), Group 2 (ILC2s), and Group 3 (ILC3s) (reviewed in detail in [2],[3]). ILC3s express IL-7 receptor alpha chain (IL-7Rα; CD127), thymic-isoform of retinoic acid-related orphan receptor gamma (RORγt) and Aryl hydrocarbon receptor (AhR), and are pivotal for the development of secondary lymphoid structures such as Peyer’s patches and lymph nodes [4]. In both mice and humans, ILC3s are predominantly found in barrier tissues [5], where they play a critical role in homeostasis and bacterial defense [6],[7]. ILC3s can be further subgrouped based on the expression of natural cytotoxicity receptors (NCR), like NKp46, and into CCR6-expressing lymphoid tissue inducer cells (LTi cells). The latter cells are indispensable for the organization of secondary lymphoid structures during mouse embryogenesis [5],[8]. ILC3s typically respond to IL-1β and IL-23 signaling by producing effector cytokines such as IL-22, IFNγ, granulocyte-macrophage colony-stimulating factor (GM-CSF), IL-17A, and IL-17F [9],[10]. These cytokines exert pleiotropic effects on multiple cell types, including epithelial cells, stromal cells, and immune cells to protect barriers, aid in tissue repair, and fight pathogens [11]–[13]. Given the diverse array of target populations, the cytokine secretion by ILC3s must be tightly regulated to prevent adverse or overshooting effects from recruited effector cells and/or induced inflammatory cytokines [9],[18]. In this context, dysfunctional ILC3s and their aberrant responses have been strongly implicated in several autoimmune and inflammatory disorders [14].

Among the 11 different members of the IL-1 ligand family[15], IL-1α and IL-1β are the most prominent and best studied cytokines, and both isoforms play critical roles in various autoimmune diseases or their corresponding animal models, such as systemic sclerosis, multiple sclerosis (MS), and inflammatory bowel disease (IBD) [16],[17]. IL-1,typically produced by macrophages, dendritic cells (DCs) and neutrophils, engages the IL-1 receptor type 1 (IL-1R1) alongside the IL-1R accessory protein (IL-1RAcP), and triggers the production of pro-inflammatory cytokines via the NF-κB and MAP kinase pathways [18]. IL-1 plays a pivotal role in both homeostasis and inflammation by promoting the priming and expansion of GM-CSF- and IL-17-producing immune cells [19],[20]. In a healthy gastrointestinal (GI) tract, the commensal microbiota stimulates macrophages to produce IL-1, which in turn induces the production of IL-2 by ILC3s. This IL-2 is important for the maintenance of intestinal regulatory T (Treg) cells [21], which themselves regulate the production of IL-23 and IL-1β by CX3CR1^+^ macrophages, thereby forming a finely tuned regulatory feedback loop [22]. Disruption of this process can lead to gut inflammation, driven by ILC3-derived IL-22 and IL-17 [23]. For example, aberrant IL-1β production by macrophages impairs IL-22 production by ILC3s, critical for protection against *C. rodentium*-induced colitis [24]. Likewise, the balance between IL-17A-producing ILC3s and Treg cells is essential for maintaining immune homeostasis. In mice lacking Treg cells, excess IL-1 signaling leads to ILC3-driven colitis due to elevated IL-17A levels [25]. In addition to its contribution to intestinal homeostasis and inflammation, IL-1 signaling in ILC3s plays a crucial role in regulating their plasticity [26] and has been implicated in multiple autoimmune disorders [27]–[29]. For instance, IL-1β promotes the differentiation of IL-17-producing ILC3s at the expense of T-bet^+^ ILC1s during inflammatory atherosclerosis [30]. IL-1 can transform ILC1s into ‘ex-ILC1s’ by upregulating the transcription factor c-Maf, which represses T-bet and promotes RORγt expression and IL-22 production [31]. In humans, IL-1, along with TGFβ and IL-23, influences ILC2s to downregulate GATA3, upregulate CCR6 and RORγt, and induces IL-17 production in conditions like psoriasis and nasal inflammation [29],[32].

Among the major pro-inflammatory cytokines implicated in ILC3-driven autoimmune pathologies, GM-CSF is a critical factor and has been strongly linked to ILC3-driven inflammation models. During intestinal inflammation in both mice (colitis) and humans (IBD), NCR^-^ ILC3s are expanded in the intestinal mucosa, leading to increased GM-CSF production, which further exacerbates inflammation by recruiting inflammatory monocytes [33],[34]. Similarly, during anti-CD40-induced acute-colitis, macrophage-produced IL-1 and IL-23 enhances GM-CSF production by ILC3s, in turn resulting in neutrophil recruitment and inflammation [35]. While these studies suggest the essential role of IL-1 signaling in GM-CSF production by ILC3s, in both homeostasis and disease contexts, there is a lack of direct evidence from *in vivo* models to corroborate these findings [36],[37]. To address this gap in knowledge, we crossed mice allowing for the conditional deletion of the IL-1 signalling receptor gene (*Il1r1)* to RORc-Cre mice and achieved IL-1R1 deletion in all RORγt-expressing cells (IL1R1^RORc^ mice). We further crossed the IL1R1^RORc^ mice to RAG1 deficient mice (RAG1^KO^) lacking B and T cells, to exclusively delete the receptor in ILC3s (IL1R1^RORc^ RAG1^KO^ mice). Using these two mouse models, we confirmed that IL-1 signalling strongly promotes GM-CSF production by ILC3s, therby providing valuble insights into their role in development, homeostasis and disease. However, aberrations in ILC3-derived GM-CSF did not significantly impact disease pathologies in autoimmune intestinal and neuronal inflammation. These findings have potential implications in the development of therapeutic interventions targeting the IL-1 signaling pathway in the treatment of immune-mediated diseases and disorders.

## Results

### IL-1 is dispensable for the development of RORγt-expressing ILC3s and T cells

We first aimed to investigate the role of IL-1 signaling in the development and differentiation of RORγt-expressing immune cells using the IL1R1^RORc^ mice. In these mice, all αβT cells as well as ILC3s lack the expression of functional IL-1R1, rendering these cells unresponsive to IL-1 signals. To confirm the targeting efficiency of RORc-Cre in ILC3s, we crossed the fate-map reporter eYFP^Rosa26^ mice to IL1R1^RORc^ mice. Using a modified flowcytometric protocol that allows staining for eYFP and transcription factor [38], we could show that the vast majority of the RORγt^+^ ILC3s express eYFP (Fig. 1A). To validate the deletion of the *Il1r1* gene in the targeted cells, ILC3s were FACS-sorted from the small intestinal lamina propria (SI-LP) of IL1R1^RORc^ mice. Approximately 95% of these sorted cells (CD45^+^ Lineage^-^ CD127^+^ CD90.2^+^ KLRG1^-^ NK1.1^-^ cells) stained positive for RORγt, indicating the predominance of ILC3s in the sorted population. Quantitative real-time PCR (qPCR) on these sorted ILC3s confirmed the absence of Il1r1 mRNA, indicating successful deletion in ILC3s (Fig. 1B).

**Figure 1:**
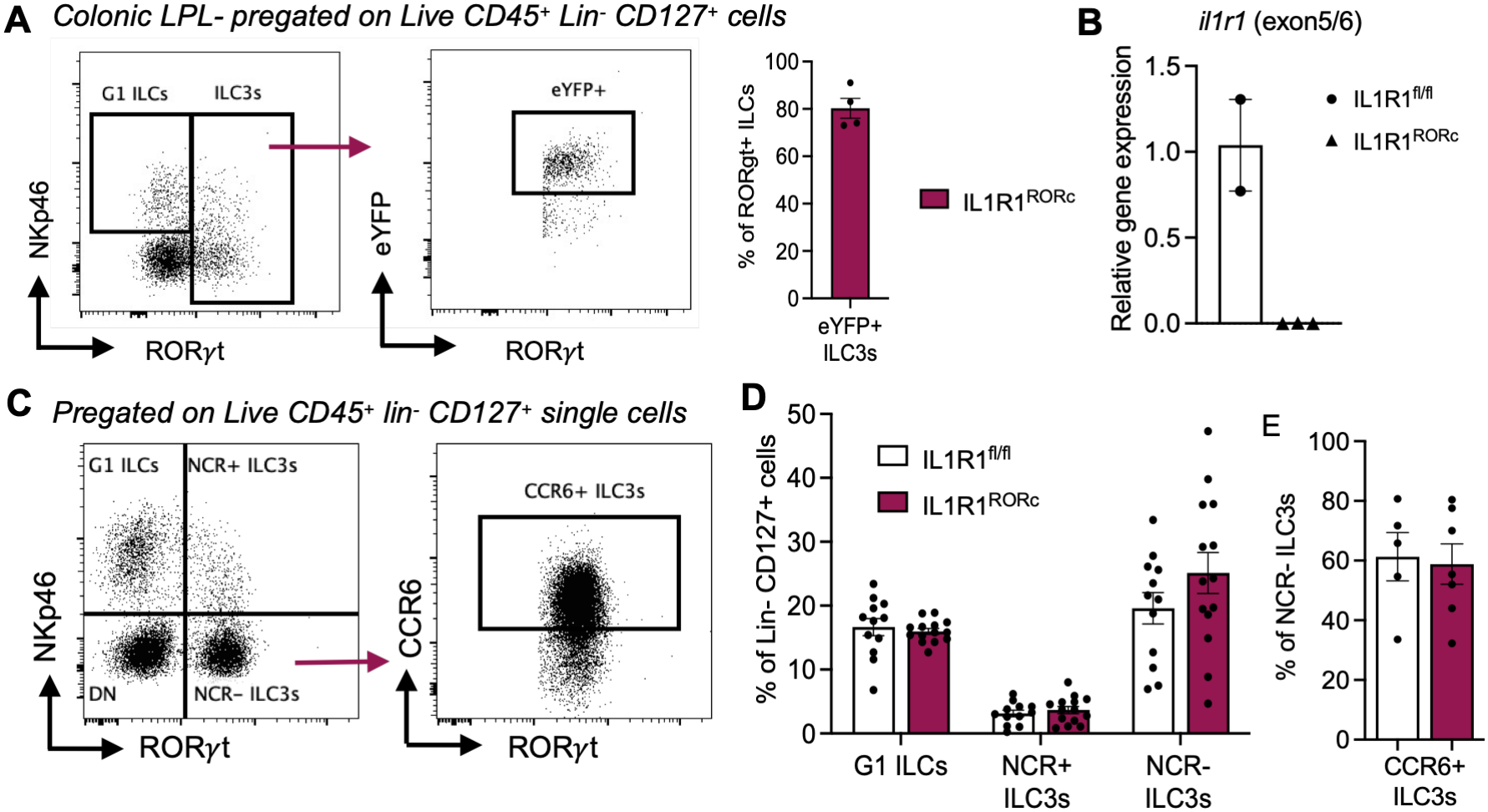
The development of RORγt+ innate immune cells in the intestine does not require IL-1. (A) Representative gating strategy for the assessment of eYFP expression in colonic-LP ILC3s to evaluate Cre efficiency, using a fate-map reporter system. The lineage gate includes CD3, CD5, CD19, TCRβ, TCRγδ, Gr-1, CD11c and FceR1a. The bar graph shows the frequency of eYFP-positive cells among total ILC3s (live CD45^+^Lin^-^ CD127^+^RORγt^+^ cells). (B) qPCR data showing the lack of *Il1r1* mRNA in ILC3s of IL1R1^RORc^ mice compared to control IL1R1^fl/fl^ mice (C) Representative gating strategy for identifying ILCs in colonic-LP single cell suspensions. The cells are pre-gated on live CD45^+^Lin^-^ CD127^+^ cells. (D) frequency of NKp46^+^ group 1 ILCs (G1 ILCs), NKp46^+^ RORγt^+^ (NCR^+^) ILC3s and NKp46^-^ RORγt^+^ (NCR^-^) ILC3s from Lin^-^ CD127^+^ cell populations in the intestinal-LP of IL1R1^RORc^ mice compared to control IL1R1^fl/fl^ mice. (E) Comparison of the frequencies of CCR6^+^ ILC3s in the colonic-LP of IL1R1^RORc^ mice versus IL1R1^fl/fl^ mice. Data represented in D, and E, are cumulative results from two individual experiments. All the experiments were repeated at least two times with at least n=2. Each dot represents one mouse. Statistical significance was assessed using unpaired two-tailed student T-test. All values in the figures are represented as mean ± SEM, and p-values are denoted with significance thresholds: p < 0.05*, p < 0.01**, and p < 0.001***.

IL-1 has previously been postulated to moderate the plasticity between ILC subsets along with IL-23 and TGF-β [4],[26],[29]. We therefore analyzed the composition of these innate immune cell populations in the SI- and colonic-LP. From the CD45^+^ Lin^-^ CD127^+^ population, ILC1s, NCR^+^ ILC3s, NCR^-^ ILC3s and CCR6^+^ ILC3s were identified and analysed (Fig. 1C). Interestingly, we observed no major alterations in the frequencies of the different ILC subsets in the colon (Fig. 1D and E) and SI-LP (Fig. S1A and B), when comparing IL1R1^RORc^ to control mice. RORγt-Cre is active not only in ILC3 but also in IL-17 producing γδ T cells and in all αβ T cells due to Cre-expression in the thymus. We found that similar to ILCs, the frequencies of these T cell subsets remained unchanged in the intestinal LP of IL1R1^RORc^ mice (Fig. S1C-E). Together, these findings suggest that IL-1 signaling is dispensable for the development and differentiation of RORγt-expressing immune cells under homeostatic conditions.

### Severity of intestinal inflammation is not dependent on IL-1 signaling in ILC3s

To investigate the role of IL-1 signaling on ILC3s during acute intestinal inflammation, we employed the DSS-colitis model (Fig. 2A). IL1R1^RORc^ mice displayed colitis-induced weight loss similar to what we observed in littermate controls (Fig. 2B). To quantify the extent of inflammation in vivo, mini endoscopy was performed at d0 (base line) and at d10, when the mice start gaining weight (recovery phase), and the murine endoscopic index of colitis severity (MEICS) was assessed[39]. Both IL1R1^RORc^ and control mice had similar MEICS scores (Fig. 2C) and no visual differences in the extent of inflammation were observed (Fig. S2D). To confirm that indeed the lack of IL-1 signaling in ILC3s did not affect disease severity of DSS colitis, inflammation and architectural damage were examined histopathologically and revealed the same extent of pathology in IL1R1^RORc^ compared to control mice (Fig. S2G,H).

**Figure 2:**
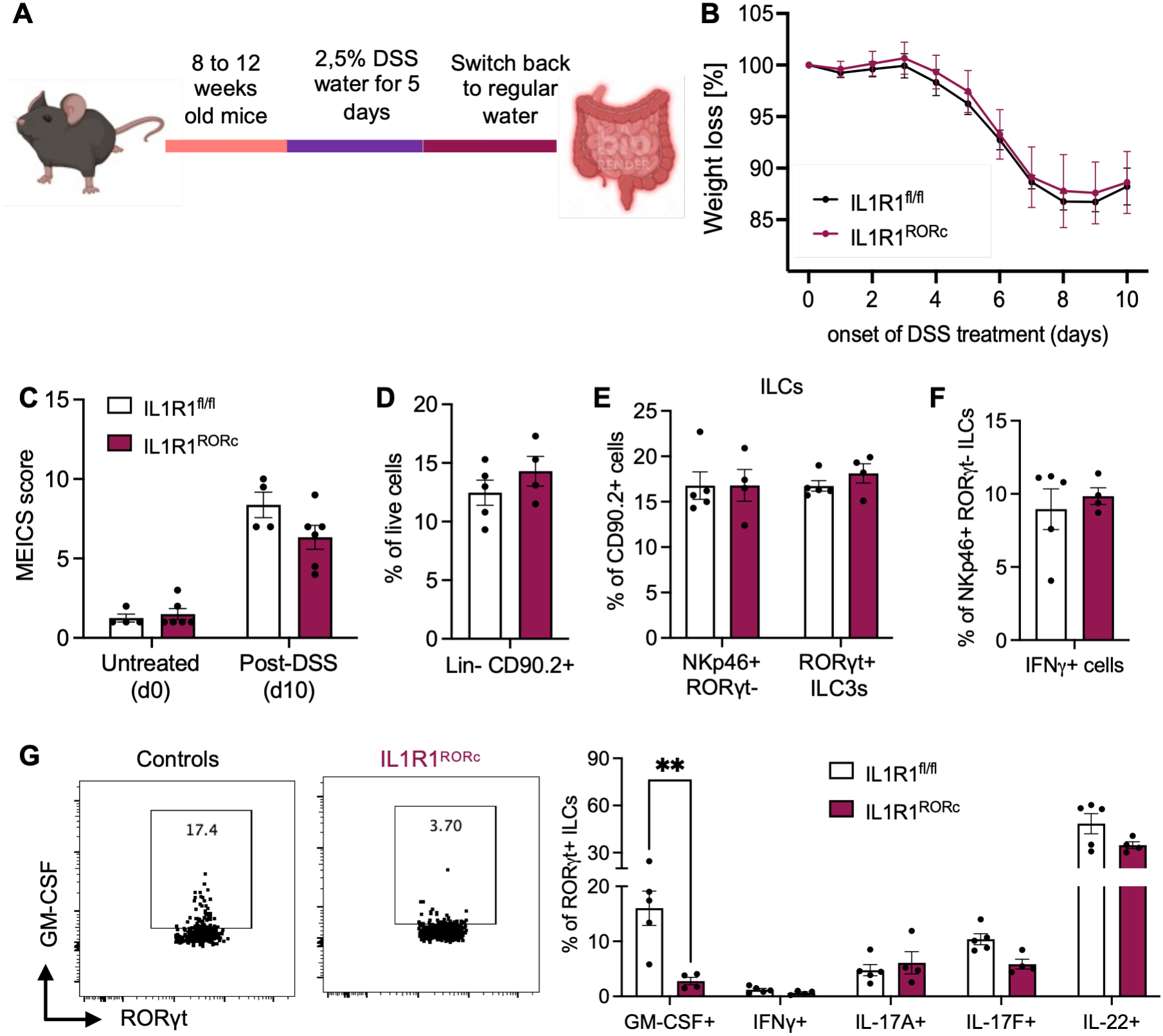
The absence of IL-1 signaling on ILC3s does not alter to the severity of DSS-colitis. DSS-colitis was induced in 7–8-week-old IL1R1^RORc^ mice and their littermate controls, to study the role of IL-1 signaling in RORγt expressing ILC3s and T cells during acute intestinal inflammation (A) The experimental set up for inducing DSS-colitis, mice were given DSS- in drinking water for 5 days and then switched to regular water. The peak of disease usually is about 5 days after switch to regular water. (B) Weight loss curve of IL1R1^RORc^ during DSS-induced intestinal inflammation compared to their littermate controls. (C) Murine endoscopic index of colitis severity (MEICS score) was measured using mini endoscopy on IL1R1^RORc^ mice and their littermate controls before DSS treatment and post-colitis onset. (D-G) The frequencies of (D) Total Lin^-^ CD90.2^+^ cells (ILCs), (E) NCR_+_ and NCR^-^ ILC3s and (F) IFNγ producing NKp46^+^ RORγt^-^ ILC1s in the colonic-LP of IL1R1^RORc^ mice and their littermate controls during peak of DSS-colitis. (G) Representative FACS plots showing the increased production of GM-CSF by colonic RORγt^+^ ILC3s during in IL1R1^RORc^ mice compared to their littermate controls. The bar graphs show the frequencies of all the major cytokines produced by RORγt^+^ ILC3s, during acute intestinal inflammation in IL1R1^RORc^ mice versus their controls. All the experiments were repeated at least two times with at least n=4. Each symbol represents one mouse. Statistical significance was assessed using unpaired two-tailed student T-test or 2-way ANNOVA. All values in the figures are represented as mean ± SEM, and p-values are denoted with significance thresholds: p < 0.05*, p < 0.01**, and p < 0.001***.

To evaluate colonic inflammation on the cellular level, we analyzed the LP leukocytes via flow cytometry at d10. Similar to what was observed in the steady state, there were no significant differences in total T cells (Fig. S2A), their RORγt-expressing effector subsets (Fig. S2B), or their proinflammatory cytokine production (Fig. S2C) during DSS colitis. Since myeloid cells are critical for both the induction and recovery of DSS-induced acute colitis [40]–[42], we also checked for their frequencies in IL1R1^RORc^ mice and found similar frequencies as in the control mice (Fig. S2E,F). The inflamed colon revealed also no significant differences in the frequencies of total ILCs (Fig. 2D), their NCR^+^ and NCR^-^ subsets (Fig. 2E), or IFNγ-producing inflammatory ILC1s (Fig. 2F). Likewise, IL1R1-deficient ILC3s expressed similar levels of their signature cytokines IL-17A, IL-17F, and IL-22 (Fig. 2H). However, the same ILC3s presented a striking defect in the production of GM-CSF when compared to control cells (Fig. 2G). These findings indicate that IL-1 signaling in ILC3s is dispensable for the pathology of DSS-induced acute colitis, despite a marked failure of ILC3s to produce proinflammatory GM-CSF.

### IL-1 regulates GM-CSF production by ILC3s

In order to study the role of IL-1 signaling specifically in ILC3s, and to eliminate the potential contribution of T cells to our findings, we crossed the IL1R1^RORc^ strain to the lymphocyte-deficient RAG1 knockout (RAG1^KO^) background, thus restricting the deletion of IL1R1 to ILC3s. In line with our previous observations in IL1R1^RORc^ mice, steady state IL1R1^RORc^ RAG1^KO^ mice showed no significant differences in the frequencies of ILC3s in the absence of functional IL-1 signaling in both the colonic- (Fig. 3A) and SI-LP (Fig. 3B). The observed reduction in the GM-CSF production by ILC3s lacking IL-1R1 during DSS-colitis was also recapitulated When ILC3s isolated from the steady state LP of IL1R1^RORc^ RAG1^KO^ mice were stimulated (Fig. 3C). ILC3s express IL-23R and IL-1R1 and can respond to myeloid-derived IL-23 and IL-1 by producing effector cytokines like IL-22, IL-17A and GM-CSF [3]. To test if the observed reduction in GM-CSF production is owing to their inability in responding to IL-1, we FACS-sorted SI-LP ILC3s from IL1R1^RORc^ RAG1^KO^ and control mice and cultured them in the presence of IL-1β, with or without additional IL-23 stimulation. Indeed, regardless of the culture condition, ILC3s lacking IL-1R1 failed to express *csf2* mRNA (Fig. 3D). Accordingly, GM-CSF protein levels in the supernatant were significantly reduced in IL-1R1-deficient ILC3 cultures (Fig. 3E). These data collectively confirm that while IL-1 signaling is dispensable for the development of ILC3s, it is crucial for their GM-CSF production.

**Figure 3:**
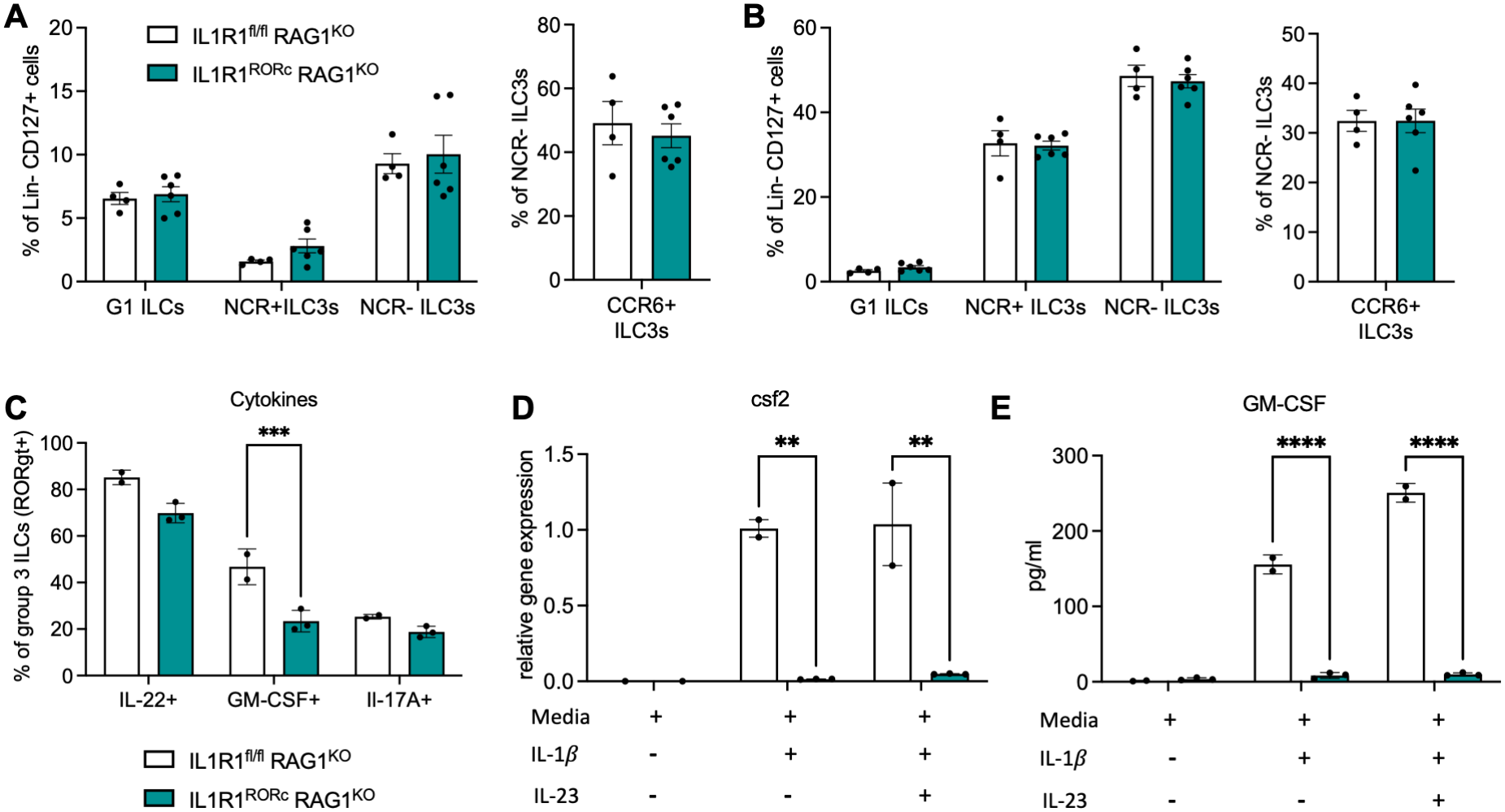
IL-1 is required for GM-CSF production by intestinal ILC3s. IL1R1^RORc^ RAG1^KO^ mice lacking adaptive immune cells, were used to confirm if the contribution of IL-1 signaling in the development and homeostatic function of ILC3s. (A,B) ILCs in the intestinal -LP of IL1R1^RORc^ RAG1^KO^ and of IL1R1^fl/fl^ RAG1^KO^ mice(littermate controls). Frequencies of G1 ILCs, NCR^+^ and NCR- ILC3s in the (A)colonic- and (B) SI-LP of IL1R1^RORc^ RAG1^KO^ mice compared to their littermate controls. (C) frequency of GM-CSF, IL-22 and IL-17A producing ILC3s in the SI-LP of LP of IL1R1^RORc^ RAG1^KO^ mice and littermate controls, showing significant reduction of GM-CSF producing ILC3s. (D,E) GM-CSF production by ILC3s lacking IL1R1. ILC3s were sorted from the SI-LP of IL1R1^RORc^ RAG1^KO^ and of IL1R1^fl/fl^ RAG1^KO^ mice, and cultured with no cytokines, only IL-1β and IL-1β with IL-23. (D) qPCR was performed on by cultured ILC3s to measure expression levels of csf2 mRNA. Relative gene expression is indicated compared to β-Actin as house keeping gene (E) GM-CSF levels in the supernatant of cultures ILC3s was measured using Luminex assay. All the experiments were repeated at least twice with at least n=2. Each symbol represents one mouse. Statistical significance was assessed using unpaired two-tailed student T-test or 2-way ANNOVA. All values in the figures are represented as mean ± SEM, and p-values are denoted with significance thresholds: p < 0.05*, p < 0.01**, and p < 0.001***.

### GM-CSF produced by ILC3s is expendable during intestinal inflammation

We next wanted to identify the specific impact of ILC3-derived GM-CSF in intestinal inflammation, for which we employed chronic T-cell dependant transfer colitis as well as acute anti-CD40 colitis. Two weeks post-transfer of naïve CD45.1^+^ donor T cells, IL1R1^RORc^ RAG1^KO^ mice presented a weight loss curve comparable to that of control mice (Fig. 4A). In line with this observation, endoscopic analysis showed comparable inflammation in IL1R1^RORc^ RAG1^KO^ versus control mice, as determined by the MEICS scores (Fig. 4B). At the peak of disease, we observed no significant differences in the total frequencies of live CD45^+^ cells, donor T cells(Fig. 4C), or host ILCs (Fig. 4D, gating strategy Fig. S3A). However, there was a trend towards increased ILC3s in IL1R1^RORc^ RAG1^KO^ mice (Fig. 4D). When analyzing cytokine production by donor T cells and host ILC3s, we detected no significant differences (Fig. S3B,C; 4E), with the exception of a consistent reduction in GM-CSF–producing IL1R1^RORc^ RAG1^KO^ ILC3s (Fig. 4E). To further evaluate the level of inflammation, we scored the extent of tissue damage through histological analysis (Fig. S4D, E), which altogether confirmed an equal degree of inflammation in IL1R1^RORc^ RAG1^KO^ and control mice. Collectively, these data affirm that IL-1 signaling through ILC3s does not contribute to chronic intestinal inflammation.

**Figure 4:**
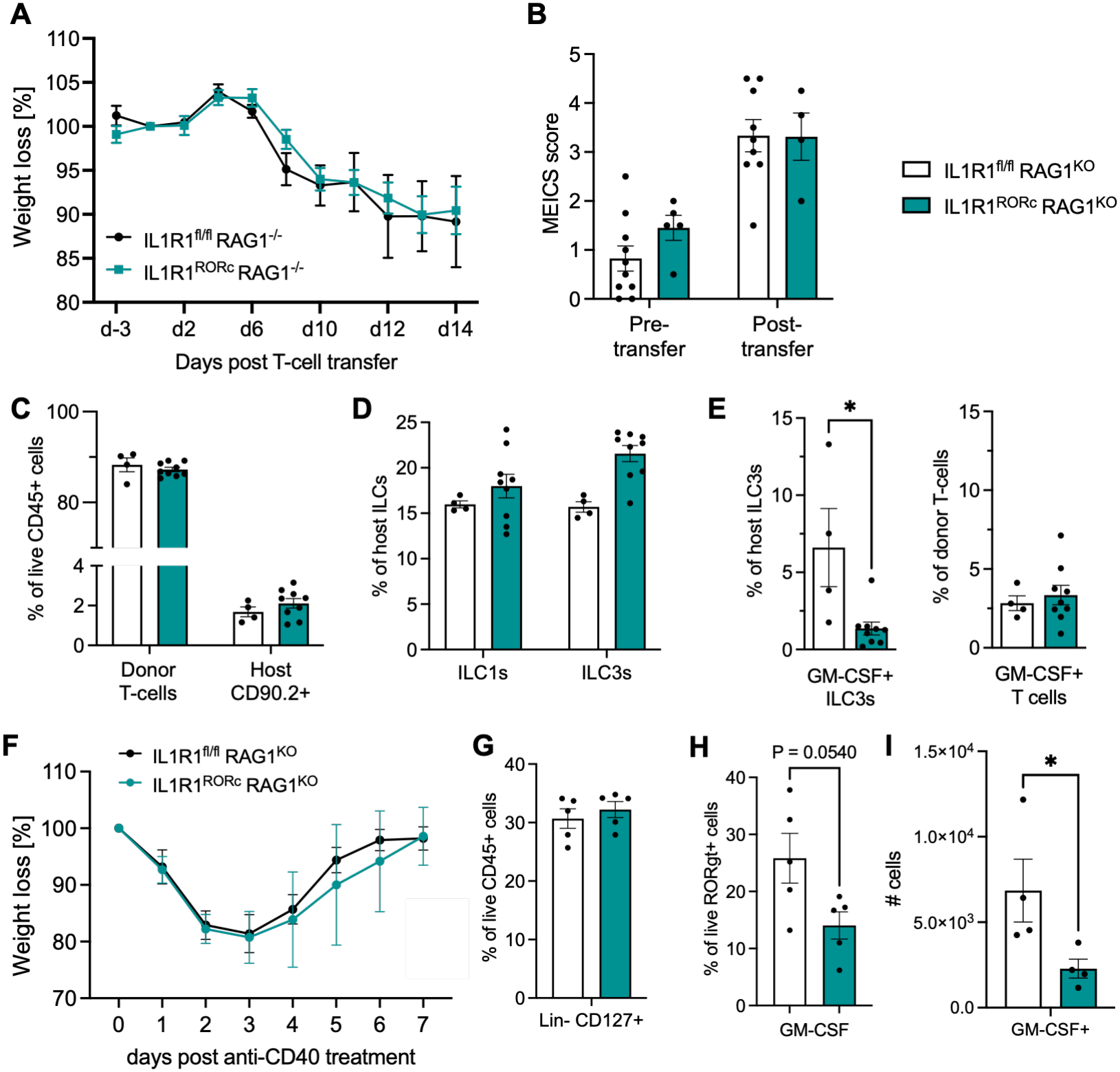
IL-1 signaling is critical for GM-CSF production by ILC3s during acute and chronic intestinal inflammation. (A-E) Transfer colitis was done to induce chronic intestinal inflammation in in IL1R1^RORc^ RAG1^KO^ and their littermate controls. (A) Weight loss curve of the mice depicting percent body weight compared to the original weight of the animals before transfer of naïve T cells. The mice were weighed every other day to monitor the weight loss in IL1R1^RORc^ RAG1^KO^ compared to their littermate controls. (B) MEICS score of the inflammation in IL1R1^RORc^ RAG1^KO^ compared to their controls, during chronic colonic inflammation. Mini endoscopy was performed before the start and before the termination of the experiment to monitor the inflammation in vivo. At the peak of disease, the immune cells in the colonic-LP were isolated and analyzed using flowcytometry. Frequency of (C) donor T cells and host ILCs, (D) ILC1s and ILC3s from total host ILCs and (E) GM-CSF producing host-ILC3s and donor-T cells in the inflamed colonic-LP. (F-I) Anti-CD40 colitis was induced in IL1R1^RORc^ RAG1^KO^ and control IL1R1^fl/fl^ RAG1^KO^ mice to assess the significance of GM-CSF produced by ILC3s in acute intestinal inflammation. (F) A weight loss curve over 7 days post-anti-CD40 injection. At the peak of inflammation, frequencies of lin^-^ CD127^+^ ILCs(G) remain constant, but frequencies(H) and number(I) of GM-CSF-producing ILC3s show a strong reduction in IL1R1^RORc^ RAG1^KO^ mice compared to control mice. All the experiments were repeated at least two times with at least n=4. Each symbol represents one mouse. Statistical significance was assessed using unpaired two-tailed student T-test or 2-way ANNOVA. All values in the figures are represented as mean ± SEM, and p-values are denoted with significance thresholds: p < 0.05*, p < 0.01**, and p < 0.001*.

Given the strongly diminished GM-CSF production by IL-1R–deficient ILC3s, we next examined its significance in anti-CD40–induced acute intestinal inflammation. In this well-defined model, CD40 engagement triggers the release of IL-23 from macrophages, which then prompts ILC3s to release inflammatory cytokines, including GM-CSF and IL-22 [35],[43]. IL1R1^RORc^ RAG1^KO^ and control mice were injected with anti-CD40 antibody, and disease was monitored for seven days post injection (dpi). We found an equal degree of weight loss in both IL1R1^RORc^ RAG1^KO^ as well as control mice throughout the course of the disease (Fig. 4F). Previous studies have shown that in the anti-CD40 model, GM-CSF levels peak at dpi 3, subsequently leading to neutrophil infiltration that peaks at dpi 7 [35],[44]. When we analyzed the colonic-LP at dpi 3, we found no differences in the frequencies of total ILCs (Fig. 4G), ILC3s (Fig. S3G), or cytokine-producing ILC3s (Fig. S3H), with the exception of a significant reduction in GM-CSF–producing ILC3s between the two groups (Fig. 4H,I). We found an increase of infiltrating neutrophils in treated mice compared to uninjected controls, thereby confirming the validity of the disease model, however, no differences could be observed when comparing the two treated groups (Fig. S3F). To validate the extent of tissue damage at dpi 7, tissue sections from the inflamed proximal colon were stained and analyzed via H&E histology. The extent of inflammation, apoptosis, and regeneration was found to be similar between both anti-CD40 treated groups (Fig. S3I). In conclusion, these data demonstrate that while IL-1 signaling in ILC3s is crucial for GM-CSF production during both homeostasis and inflammation, the strongly reduced amount of GM-CSF secreted by ILC3s does not alter the disease pathology.

### Reduced GM-CSF production by ILC3s does not alter neuroinflammation

GM-CSF production by T cells is dependent on RORγt expression and plays a critical role in the development of autoimmune neuroinflammation [20],[45]. To investigate whether GM-CSF produced by RORγt+ ILC3s also contributes to neuroinflammation, we induced MOG_35-55_ experimental autoimmune encephalomyelitis (EAE) in IL1R1^RORc^ mice and their control littermates. As can be seen in Fig. S4A, IL1R1^RORc^ mice developed EAE to a significantly lower degree, which was further confirmed by quantifying the peak disease severity of individual mice (Fig. S4B). When analyzing immune cell infiltrates at the peak of EAE, we found equal frequencies of MOG antigen-specific CD4^+^ T-cells in the CNS (Fig. S4C). This finding was unsurprising, since ◻◻ T cells are also targeted by the Rorc-Cre and the importance of IL-1 signaling for GM-CSF production by T cells has been demonstrated already [20],[46]. To clarify whether GM-CSF produced by ILC3s contributes to the decrease in clinical scores, we induced passive EAE in IL1R1^RORc^ RAG1^KO^ and littermate control mice (protocol shown in fig. S5D). In contrast to the active disease model, we did not find alterations of the clinical disease curves when ILC3s were depleted of IL-1 signaling (Fig. S5E), confirming that GM-CSF produced by ILC3s is not a critical driver of neuroinflammatory pathology. This indicates that in contrast to T cells, the level of ILC3-produced GM-CSF is redundant in neuroinflammation.

## Discussion

GM-CSF is a pleiotropic cytokine secreted by both immune and epithelial cells that exerts profound effects on myeloid cell differentiation, survival, and activation[47]. ILC3-derived GM-CSF contributes to shaping the tissue microenvironment at barrier surfaces and host defense, by promoting the recruitment and activation of mononuclear phagocytes and neutrophils[22],[48]. Among the cytokines that regulate GM-CSF production by ILC3s, IL-1 has emerged as a particularly potent driver, alongside IL-23 [3],[33]. Previous studies have reported contradictory findings on the significance of IL-1 signalling in GM-CSF production by NCR^+^ ILC3s [12],[33],[34]. However, most of these studies have been conducted *in vitro*, and the few available in vivo studies utilized mice that did not target the entire compartment of ILC3s or used complete knockout models with potential off-target effects [12],[21],[34],[49]. In this study, we identified the exact role of IL-1 signalling in the development of ILC3s, as well as the contribution of the IL-1–ILC3–GM-CSF axis to intestinal and neuronal inflammation, using two genetically modified mouse models lacking IL-1 signalling in all RORγt^+^ immune cells (IL1R1^RORc^) and specifically on ILC3s (IL1R1^RORc^RAG1^KO^). The need to use the lymphocyte deficient RAG1^KO^ mice is owing to the fact that ILCs and T cells share a close functional interdependence. This, together with their shared origin from a common progenitor, accounts for their highly similar receptor and transcription factor profiles, which has so far precluded the development of an ILC3-specific Cre line [50]–[54].

Our results confirm that IL-1 signalling is dispensable for the development of ILC3s, irrespective of the presence or absence of the adaptive immune system. While we did not observe major alterations in the numbers or frequencies of intestinal ILC3s, there was a strong reduction in their GM-CSF production upon deletion of the IL-1 signalling receptor, both at the transcriptomic and protein levels. This is in line with prior observations in RORγt^+^ Th17 cells [20], and confirms the notion that IL-1 signalling is indeed critical for the secretion of GM-CSF by intestinal ILC3s [12],[34]. However, unlike Zhou and colleagues, who showed a strong reduction in intestinal Treg cells due to aberrant IL--1-dependent IL-2 production by ILC3s [21], we did not find changes in the frequencies of Treg cells in the small intestine or colon. This discrepancy could be attributed to differences in the microbiome of the animal housing facility, which is a critical factor regulating both IL-1 and IL-23 production by myeloid cells [12],[22],[55]. Additionally, the mice used in their study were crossed to Ncr1-Cre, which does not target all ILC3s but rather a small subset of NCR^+^ ILC3s.

ILC3s are considered as a “double-edged sword” in colitis: ILC3-derived IL-17, IFN-γ, and IL-22 can drive inflammation, while IL-22 also plays a crucial role in promoting tissue repair and recovery in DSS-induced inflammation [33],[56],[57]. Similar features apply to GM-CSF, which has been implicated in both intestinal inflammation and tissue healing [58],[59]. Global GM-CSF knockout mice were more susceptible to DSS-induced colitis compared to their wild-type controls [48]. Using the same DSS-colitis model in IL1R1^RORc^ mice, we found a strong reduction in ILC3-derived GM-CSF, which however, did not seem to be critical for disease development or pathology. Furthermore, IFN-γ–producing ex-ILC3s, which have been shown to be critical for colonic inflammation [56], were also not significantly altered, confirming that ILC3 plasticity was not affected by the lack of IL-1 signalling. While DSS-colitis is a commonly used model to study acute intestinal inflammation, it does not faithfully represent chronic intestinal inflammation, which more closely resembles human inflammatory bowel disease. Therefore, we tested our IL1R1^RORc^ RAG1^KO^ mice in both chronic transfer colitis [60] and ILC3-derived GM-CSF-dependent acute anti-CD40 induced colitis [35]. Notably, in both models, mice lacking IL-1 signalling specifically in ILC3s developed intestinal inflammation that was indistinguishable from that observed in control mice, despite a strong and significant reduction in GM-CSF–producing ILC3s. These mice also showed similar pathological scores to control mice in both mini-endoscopic and histopathological analyses. With the exception of GM-CSF, ILC3s lacking IL-1 signalling also exhibited cytokine profiles comparable to those of control ILC3s.

It seems counterintuitive that the reduced presence of GM-CSF has no clinical consequences, neither in chronic nor in acute colitis models. However, under careful consideration of the existing evidence, our data supports the observation made by Song et al., wherein GM-CSF acts in concert with IL-22 to promote the accumulation of inflammatory myeloid cells [43]. Of note, in the here tested models, IL-22 production by ILC3s was not altered in the absence of IL-1 signaling. While Pearson et al. show that GM-CSF orchestrates anti-CD40 induced intestinal inflammation, their findings also indicate that this GM-CSF is dependent on IL-23 signalling rather than IL-1 [34],[35]. In our anti-CD40 treated IL1R1^RORc^RAG1^KO^ mice, ILC3-derived GM-CSF was reduced but not abolished completely. Therefore, it is conceivable that the residual GM-CSF production from ILC3s was induced by IL-23 rather than IL-1. Alternatively, the comparable disease pathologies between the two groups could also be due to compensatory effects of other GM-CSF–producing cells, like ILC2s and epithelial cells. We also investigated whether IL-1–induced ILC3-derived GM-CSF contributes to neuroinflammation; however, we did not observe any reduction in clinical EAE scores once T cells [20] were removed from the model. Thus similar to the intestinal inflammation models described, ILC3-derived GM-CSF may not play a significant role in neuroinflammation.

Understanding the importance of the IL-1–ILC3–GM-CSF axis is highly relevant at barrier surfaces, where microbial products and tissue stress promote IL-1 release from epithelial and myeloid cells. IL-1 can act as both an initiator and amplifier of GM-CSF secretion [20],[35],[61],[62], and integrate these danger signals to recruit myeloid cells to the site of damage. Here, we show that IL-1 signaling is indeed a critical mediator of GM-CSF production by ILC3s during both homeostasis and intestinal inflammation. However, this does not seem to have a significant impact on ILC plasticity or the clinical outcome in several models of intestinal inflammation. Although our data suggest no direct implications in the disease pathologies, the IL-1/GM-CSF axis should be carefully considered when investigating the biology of ILC3s and GM-CSF.

## Materials and methods

### Mice

The Il1r1 fl/fl mouse strain[46],[63], which has exon 5 of the Il1r1 gene flanked by loxP sites, was bred with RORc-Cre[64],[65], resulting in the creation of IL-1R1^RORc^ mouse strain, wherein all T cells and ILCs lack the IL-1R1 signaling. These mice were then crossed to Rag1 knockout(RAG1^KO^) mice lacking B and T cells to obtain the IL-1R1^RORc^ RAG1^KO^ mice lacking IL-1 signaling specifically on all ILC3s. The C57BL/6J, B6 CD45.1 and RAG1^KO^ mice were obtained from inhouse colonies. Mice were treated in accordance with local and European Community guidelines and kept under specific pathogen-free conditions in individual ventilated cages with food and water ad libitum. For all experiments, age and gender matched littermate controls carrying loxP sites without the Cre transgene were used. Experiments were conducted on mice aged 6 to 14 weeks unless mentioned otherwise.

#### Experimental Autoimmune encephalomyelitis (EAE)

50 μg of MOG_35-55_ peptide (GeneScript) was emulsified in complete Freund’s adjuvant (CFA; BD Biosciences) supplemented with 10 mg/mL of heat-inactivated Mycobacterium tuberculosis (BD Biosciences). For active EAE induction, the mice were immunized subcutaneously at the tail base with the MOG-emulsion (day 0). Along with the MOG-emulsion and on day 2 post-immunization, the mice were given 200 ng of pertussis toxin (Sigma Aldrich) in Dulbecco’s phosphate-buffered saline (PBS, Sigma) by intraperitoneal injection.

For passive EAE induction, donor C57BL/6J mice were immunized with MOG/CFA and pertussis toxin. At day 10 post immunization, the spleen and inguinal lymph nodes of the immunized mice were collected, single-cell suspensions were prepared and cultured with 20 μg/mL MOG peptide, 10 μg/mL anti-IFNγ (BioXCell), and 15 ng/mL IL-23 (Miltenyi Biotec). After 4 days of culture, the cells were harvested, and the number of blasting lymphocytes was estimated based on forward scatter (FSC) and side scatter (SSC) properties in flow cytometry acquisition. Cell suspensions were adjusted to 25 million blasting cells/mL in PBS, and 200 μL of this suspension was injected intravenously into the recipient IL-1R1^RORc^ RAG1^KO^ and control IL-1R1^fl/fl^ RAG1^KO^ mice at the tail vein. These mice were also given intraperitoneal injection of pertussis toxin (200 ng) at the same day and 2 days later, like in active EAE.

Clinical assessment of both active and passive EAE was performed daily and graded [66],[67] from 0 to 6 based on their symptoms as follows: 0- no disease/ clinical symptoms; 1- complete loss of tail tone; 1.5- partially impaired righting reflex (attempt to roll over); 2- impaired righting reflex; 2.5- partial hindlimb paralysis, staggering gait; 3- partial hindlimb paralysis; 3.5- complete hindlimb paralysis; 4- partial forelimb paralysis; 4.5, complete unilateral forelimb paralysis; 5- complete forelimb paralysis resulting in inability to move the body (moribund); and 6- dead animal.

#### Colitis

For inducing Dextran Sodium Sulphate (DSS)-colitis, 2.5% (w/v) DSS was prepared by dissolving DSS (MP Biologicals) powder to drinking water. Mice above eight weeks of age were fed this water for five consecutive days after which they were given regular drinking water. DSS induces epithelial damage followed by microbial infiltration into the intestinal LP, thereby cumulatively activating immune cells and causing inflammation. Mice were weighed daily to measure the weight loss and were sacrificed five days after the water change or if they lost 20% of their initial weight. Mini endoscopy was done two days before the start of DSS treatment and the day before termination of the experiment. For inducing transfer colitis, spleens were collected from donor B6 CD45.1 mice and single cell suspensions were pooled. Naïve CD4^+^ T cells were MACS-sorted using mouse Naïve CD4 T cell isolation kit (Miltenyi Biotec) based on the manufacturer’s instructions. 5×10^5^ cells were transferred intraperitoneally to each gender matched 8-to 12-week-old host mouse (IL1R1^RORc^ RAG1^KO^ and IL1R1^fl/fl^ RAG1^KO^) (Fig. 14). When these naïve T cells encounter the host microbiome, they are activated and produce proinflammatory cytokines, resulting in colitis [68]. The mice were weighed regularly to track disease progression and were sacrificed and analyzed when they lost between 15 to 20 % of their initial weight.

For anti-CD40 colitis induction, 8-to 12-week-old IL1R1^RORc^ RAG1^KO^ and IL1R1^fl/fl^ RAG1^KO^ mice were injected intraperitoneally with 100 μg of anti-mouse CD40 antibody (BioXcell). The mice were weighed every day from the day of injection until day 3 and day 7, when the mice were sacrificed, and organs were collected for analysis. ILCs were analyzed at the day 3 time point while infiltrating myeloid cells were analyzed at day 7.

### Isolation of immune cells

For the collection of organs, mice were sacrificed using an inhalation overdose of isoflurane (Forene®, Abbott). To isolate lamina propria–leukocytes (LPLs), the colon and small intestine were collected, and fat and Peyer’s patches were removed[69]. The tissue was thoroughly washed in ice-cold 3% media RPMI-1640 (Gibco™ by Life Technologies)) supplemented with 3% (v/v) fetal calf serum (FCS, Gibco™ by Life Technologies), 2mM L-glutamine, 20mM HEPES, 100U/ml Penicillin G, and 100 µg/mL Streptomycin (all from Gibco™ by Life Technologies) to eliminate feces and debris. The epithelial layer was then stripped by pre-digesting the tissue in 3% media with 20mM Ethylenediaminetetraacetic acid (EDTA; Merck) and 1mM dithiothreitol (DTT; Thermo Fisher Scientific). After pre-digestion, the tissue was vigourously agitated in RPMI-1640 media containing L-glutamine, Penicillin G, streptomycin, HEPES, and 2mM EDTA to remove any remaining epithelium and DTT. The cleansed tissue was mechanically dissociated in digestion media (RPMI-1640 media with 100 µg/mL of Liberase TL (Roche) and 500 µg/mL of deoxyribonuclease I (DNase I; Merck)) at 37°C for 28 minutes. Cell suspensions were sequentially passed through 100 μm and 70 μm cell strainers for further processing. Cells were kept on ice at all times in phosphate-buffered saline (PBS) (Merck) supplemented with 2% FCS (Thermo Fisher Scientific).

The obtained single-cell suspensions were resuspended in PBS containing 2% FCS, and approximately 1-2 million cells were taken for staining. For cytokine staining, 3 to 5 million cells were plated in a 96-well V-bottom plate and stimulated with 50 ng/mL PMA, 500 ng/mL ionomycin, and 1 µg/mL Brefeldin A in T cell medium (RPMI-1640 supplemented with 10% (v/v) FCS, 2mM L-glutamine, 20mM HEPES, 100U/ml Penicillin G, 100 µg/mL Streptomycin, 1mM Sodium Pyruvate, 1% (v/v) Non-essential amino acids (NEAA) (both from Gibco™ by Life Technologies), and 50 µM β-Mercaptoethanol (Sigma-Aldrich)) for 4 hours at 37°C in the dark.

To isolate immune cells from the CNS [70], the mice were transcardially perfused with 20mL NaCl following isoflurane overdose. Brain and spinal cord tissues were digested using Collagenase Type II (Gibco™ by Life Technologies) in Hanks’ balanced salt solution (HBSS) with calcium and magnesium (Gibco™ by Life Technologies) for 30 minutes at 37°C before being passed through a 70 μm cell strainer. CNS homogenates were layered onto a discontinuous 30%:37%:70% Percoll gradient and centrifuged without brakes for 40 minutes at 500xg at room temperature. Myelin was discarded, and the 37%:70% interface was collected, washed, and resuspended in T cell media for staining or restimulation. For MOG recall, the collected cells were plated in a 96-well V-bottom plate at a density of 3 million cells/well and incubated in T cell media containing 20 μg/mL MOG_35-55_ peptide and 1 µg/mL Brefeldin A for 6 hours and then stained for flow cytometry.

### Fluorescence-activated cell sorting (FACS) and flow cytometry

For flow cytometry and cell sorting, the single-cell suspensions were incubated with anti-mouse CD16/CD32 (2.4g2; BioXCell) at 4°C for 10 minutes to prevent nonspecific antibody binding by Fc receptor–bearing cells. Dead cells were excluded by adding eBioscience™ Fixable Viability Dye eFluor™ 780 (Thermo Fisher Scientific) to the staining panel. Surface staining was performed in PBS containing 2% FCS at 4°C for 30 minutes. The following antibodies were used for surface staining: T cell receptor β (TCRβ) (H57-597), TCRγδ (GL3), Thy1.2 (53-2.1), CD3ε (145-2C11), CD19 (1D3), CD5 (53-7.3), Gr-1 (RB6-8C5), FcεR1a (MAR-1), CCR6 (140706), CD127 (A7R34), NKp46 (29A1.4), CD45 (30-F11), CD45.1 (A20), CD4 (RM4-5), CD8α (5H10), Ly6C (AL-21), Ly6G (1A8), CD11b (M1/70), CD11c (N418/HL3), and MHC-II (M5/114.15.2). When biotinylated antibodies were used, surface staining was followed by incubation with fluorescence-coupled streptavidin (BD Biosciences or Thermo Fisher Scientific) at 4°C for 20 minutes. To stain for eYFP expression, the cells were fixed with 2% formaldehyde (FA) to preserve the expression of fluorescent proteins[38]. For intracellular staining, cells were fixed and permeabilized with Cytofix/Cytoperm (BD Biosciences) for cytokine staining or FoxP3/Transcription Factor Staining Buffer (Thermo Fisher Scientific) for transcription factor staining according to the manufacturer’s recommendations. Cells were stained in the respective buffers at 4°C for 45 to 90 minutes, using the following antibodies: FoxP3 (FJK-16s), GM-CSF (MP1-22E9), IFNγ (XMG1.2), IL-17A (eBio17B7), IL-17F (9D3.1C8), IL-22 (polyclonal), Eomes (Dan11mag), CD154 (MR1), and retinoic acid receptor (RAR)–related orphan nuclear receptor gamma t (RORγt) (B2D/Q31-378). All biotinylated and fluorescence-conjugated antibodies were purchased from BD Biosciences, BioLegend, R&D Systems, or Thermo Fisher Scientific (Invitrogen and eBioscience).

Stained cells were acquired with a FACS Canto II cytometer (BD Biosciences) for flowcytometry and FACS Aria (BD Biosciences) for sorting, using FACS Diva software (BD Biosciences). Flow cytometry data were analyzed with FlowJo software version 9 or higher (Flowjo, LLC). For all analyses, doublets (FSC and SSC properties) and dead cells (dye inclusion) were excluded, and only live CD45+ cells were considered. To gate on ILCs, from the CD45^+^ Lin^-^ CD127^+^ population, ILC1s were defined as NCR^+^ RORγt^-^ cells, whereas ILC3s were sub-classified into NCR+ ILC3s (NKp46^+^ RORγt^+^), NCR- ILC3s (NKp46^-^ RORγt^+^), and CCR6^+^ ILC3s (CCR6^+^ cells among NCR- ILC3s, as shown in Fig. 1C).

### ILC3 culture

For ILC3 stimulations, the sorted cells (lineage^-^ CD127^+^ NK1.1^-^ KLRG1^-^) were stimulated with 20 ng/mL IL-1β and IL-23 (both from BioXcell) in T cell medium overnight at 37°C with 5% CO_2_. After 14 hours, 100 µl of supernatant was collected for Luminex, and T cell medium containing 1 µg/mL Brefeldin A was added and incubated for 4 hours at 37°C in the dark and then stained for flow cytometry or snap-frozen in liquid nitrogen for RNA isolation.

### Quantitative real time PCR (qPCR)

Sorted and/or stimulated cells were snap-frozen and stored at −80°C. mRNA extraction was conducted using the RNeasy® Plus Micro Kit (Qiagen) following the manufacturer’s instructions. The concentration of nucleic acids was determined by measuring the absorbance at 260 nm and 280 nm using NanoDrop™ (Thermo Fisher Scientific). Equal amounts of RNA from all samples were utilized for subsequent assays. cDNA was synthesized using 200–1000 ng of total RNA with SuperScript II reverse transcriptase (Invitrogen), and then employed for qPCR, which was carried out with the Step One Plus™ Real-Time PCR System (Life Technologies) using SYBR Green (Promega). Fold enrichment was calculated using the Delta–Delta CT method normalized to Hypoxanthine-guanine-phosphoribosyl transferase (HPRT) as the housekeeping reference. Primers for HPRT, IL1R1, and GM-CSF were purchased from Qiagen or Metabion (Metabion).

### Luminex

The collected supernatant was frozen at −20°C. 20mL of the supernatant was used for measuring cytokine levels using GM-CSF targeting Luminex® High Performance Assays (Luminex) following the vendors instructions.

### Histology and pathological scoring

For the collection of organs, mice were euthanized using an inhalation overdose of isoflurane. The colon was collected and cleaned of feces and fat tissue. The tissue was then rinsed with ice-cold PBS and fixed in 4% Paraformaldehyde (PFA; sold as Roti-Histofix 4%, Carl Roth) overnight at 4°C. Subsequently, the fixed tissue was transferred into PBS containing 0.1% Sodium Azide (NaN3; Applichem). The fixed tissue was embedded in paraffin blocks, sectioned into 3 µm thick slices and stained with hematoxylin and eosin (performed by the Tissue Biobank of the University Medical Center Mainz). Histopathological processing and scoring were performed by experienced pathologists (MOM, MMG; Institute of Pathology, Universitätsmedizin, Mainz) using standardized practices and scoring systems as detailed in Erben et al, 2014 and Joyce-Shaik et al, 2019 [44],[71].

### Mini-Endoscopy

Mice were anesthetized intraperitoneally with PBS containing ketamine (sold as Ketamin-hameln 50mg/mL, Hameln Pharma plus GmBH) and xylazin (sold as Rompun 2%, Bayer). The eyes were covered with 5% dexpanthenol (sold as Benpanthen, Bayer) to prevent them from drying out. Endoscopy was performed and recorded using a mini-endoscopy machine (Karl Storz). Scoring was performed using the Murine Endoscopic Index of Colitis Severity (MEICS) score as described in Koelink et al, 2018[39].

### Statistics

All statistical analyses were conducted, and graphs were generated using Prism (GraphPad, Version 8.0 or above). Differences between two groups was assessed using unpaired, two-tailed Student’s t-test. For comparative analyses of three or more groups, one-way ANOVA followed by tests with Bonferroni correction, or two-way ANOVA was employed, as specified in the figure legends. All values in the figures are represented as mean ± SEM, and p-values are denoted with significance thresholds: p < 0.05*, p < 0.01**, and p < 0.001***.

## Author contributions

A.S., T.R. and A.W. conceptualised the project and designed the study. A.S. performed experiments, analyzed and interpreted data, and wrote the manuscript. K.C. performed experiments and edited the manuscript. S.G. provided technical support with experiments. M.O.M. and M.M.G. performed histopathology and analyzed the data. I.A.M and A.D. provided critical expertise and edited the manuscript. T.R. and A.W. directed the study and edited the manuscript. All authors reviewed and approved the final version of the manuscript.

## Acknowledgements

The authors would like to thank Michaela Blanfeld, Elena Zurkowski and Dr. Anna Ebering for technical support. We are grateful to all members of the A.W. laboratory for their assistance and valuable suggestions throughout this work. We also acknowledge the support of the Core Facility Flow Cytometry at the Research Center for Immunotherapy (FZI), the Translational Animal Research Center (TARC), and the Tissue Biobank of the University Medical Center Mainz. In addition, we thank Claudia Braun (Histo CF) for technical support with immunohistochemistry. This work was funded by grants from the Deutsche Forschungsgemeinschaft (DFG, German Research Foundation) project number 318346496 – SFB1292/2 to AW and MMG (TPQ1), project number 490846870 – TRR355/1 to AW and TR, project number 532695030 to TR, and SPP1937 project number 273942223, sub-projects DI 764/9-2 (AD) and WA 1600/11-1 (AW and TR).

## Ethics statement

The animal experiments have been approved by the local ethical committee. All procedures were performed adhering to the guidelines of the central animal facility institution (TARC, University of Mainz) as well as the national guidelines.

