## Supplementary Figures for "IL-1 promotes GM-CSF production by group 3 innate lymphoid cells"

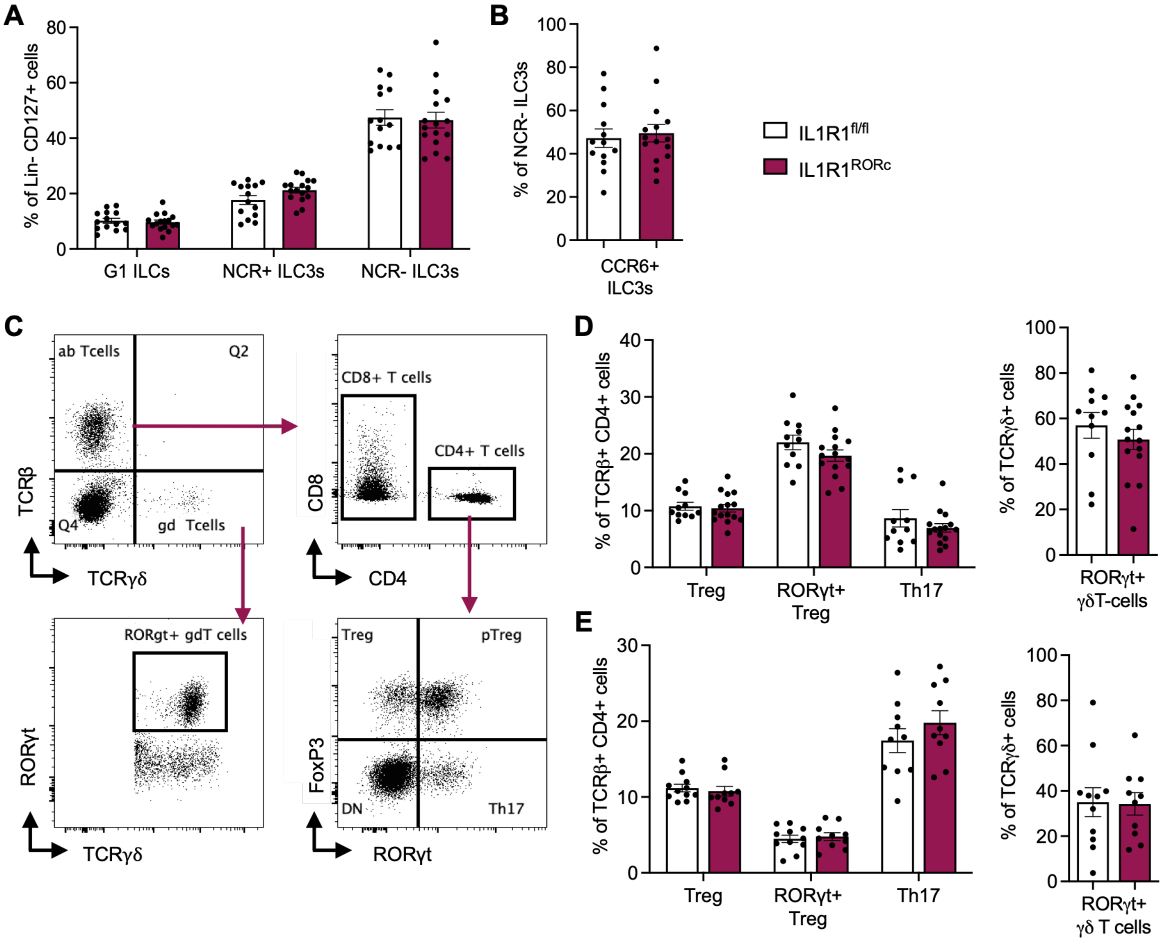



**Supplementary Figure 1:** Comparative analysis of ILCs and T-cells in the intestinal LP of $IL1R1^{RORc}$ and littermate controls to study the role of IL-1 signalling in cell development. A, B) Comparative analysis of the frequencies of (A) ILC1s and ILC3s and (B) $CCR6^{+}$ ILC3s in the SI-LP of $IL1R1^{RORc}$ mice compared to control $IL1R1^{fl/fl}$ mice. (C) Representative gating strategy of T cells in the colonic-LP. From live $CD45^{+}$ cells, TCRβ and TCRγδ expression was used to distinguish between αβ T cells and γδ T cells. From γδ T cells, IL-17-producing cells were identified using RORγt expression. From the total αβ T cells, thymus-derived regulatory T cells (tTregs), IL-17 producing helper T cells (Th17s) and pTregs were identified based on expression of FoxP3, RORγt and co-expression of RORγt and FoxP3 respectively. (D, E) tTregs, pTregs, Th17s and $ROR\gamma t^{+}$ γδ T cells in steady-state colonic-LP (D) and SI-LP (E) of steady state $IL1R1^{RORc}$ compared to littermate controls. Data represented in A, B, D, and E, are cumulative results from two individual experiments. All the experiments were repeated at least three times with at least n=4. Each symbol represents one mouse. Statistical significance was assessed using unpaired two-tailed student T-test. All values in the figures are represented as mean ± SEM, and p-values are denoted with significance thresholds: $p < 0.05$*, $p < 0.01$**, and $p < 0.001$***.

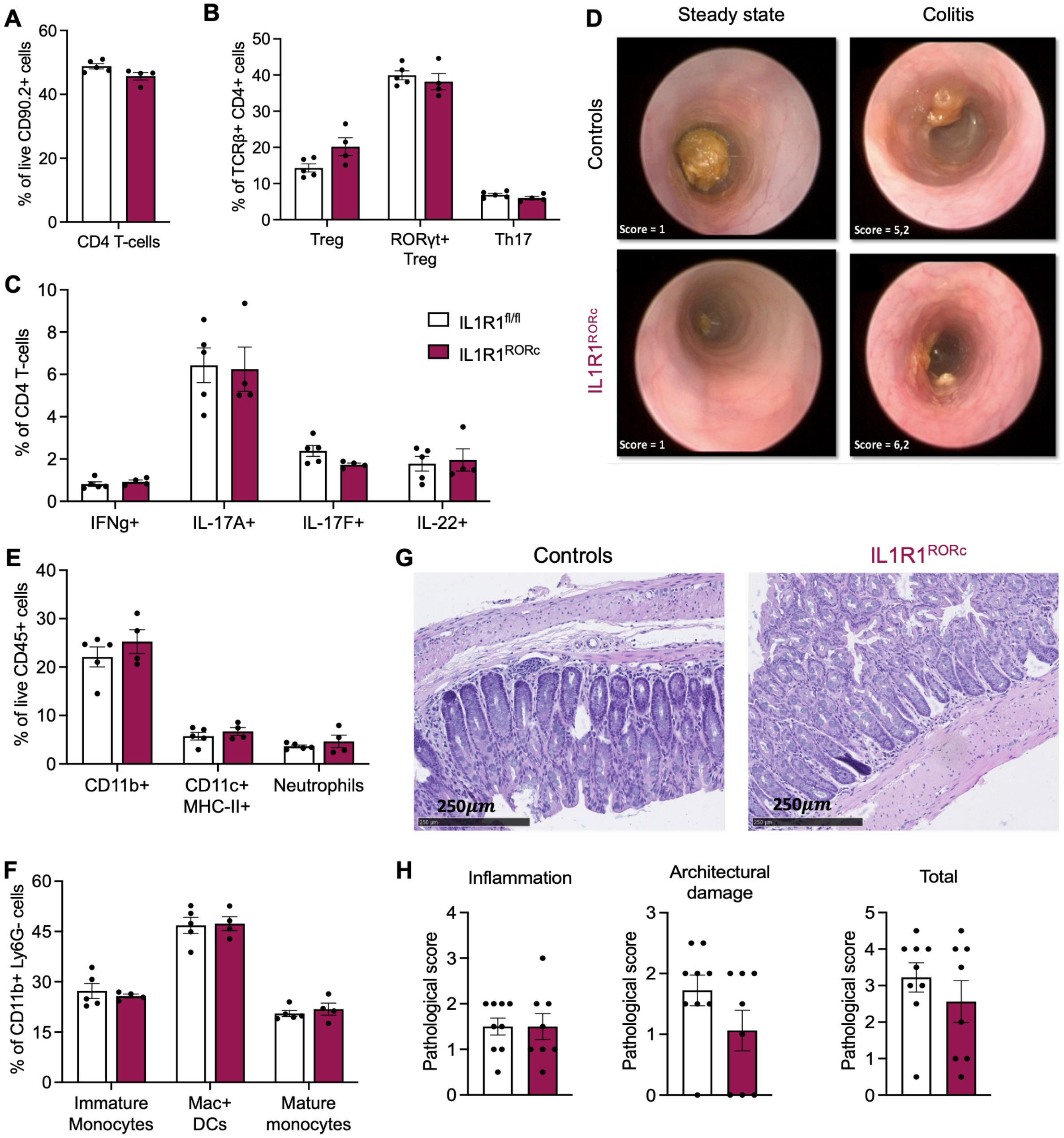


**Supplementary fig. 2:** T cells and myeloid cells in the inflamed colons of DSS-colitic mice do not show any differences compared to control mice. (A-C) Frequencies of (A) total $CD4^+$ T-cells, (B) tTregs, pTregs and Th17 cells and (C) pro-inflammatory cytokine production by $CD4^+$ T cells in colonic-LPL of $IL1R1^{RORc}$ mice compared to littermate controls during acute intestinal inflammation. (D) Representative images from the mini endoscopy at the peak of DSS-colitis used for calculating the MEICS score. (E) Frequencies of $CD11c^+$ $MHC\text{-}II^+$ dendritic cells (DCs), $CD11b^+$ $Ly6G^-$ myeloid cells and $CD11b^+$ $Ly6G^+$ neutrophils from total live $CD45^+$ cells. (F) Subtypes of $CD11b^+$ $Ly6G^-$ myeloid cells distinguished based on their expression of MHC-II and Ly6C, into $MHC\text{-}II^+$ $Ly6C^-$ macrophages and dendritic cells (DCs), $MHC\text{-}II^+$ $Ly\text{-}6C^+$ mature/maturing monocytes and $MHC\text{-}II^-$ $Ly6C^+$ immature monocytes. (G) Representative cross-sectional images of the H &

E staining of the inflamed colons of $IL1R1^{RORc}$ mice compared to littermate controls used for histopathological scoring. (H) Scored inflammation and architectural damage of the tissue at the peak of DSS colitis. Both the individual and the cumulative histopathological scores from of $IL1R1^{RORc}$ mice were compared to the inflammation scores of littermate controls to see the relative contribution of IL-1 signaling in ILC3s to the disease. All the experiments were repeated at least two times with at least n=4. Each symbol represents one mouse. Statistical significance was assessed using unpaired two-tailed student T-test or 2-way ANOVA. All values in the figures are represented as mean ± SEM, and p-values are denoted with significance thresholds: $p < 0.05$*, $p < 0.01$**, and $p < 0.001$***.

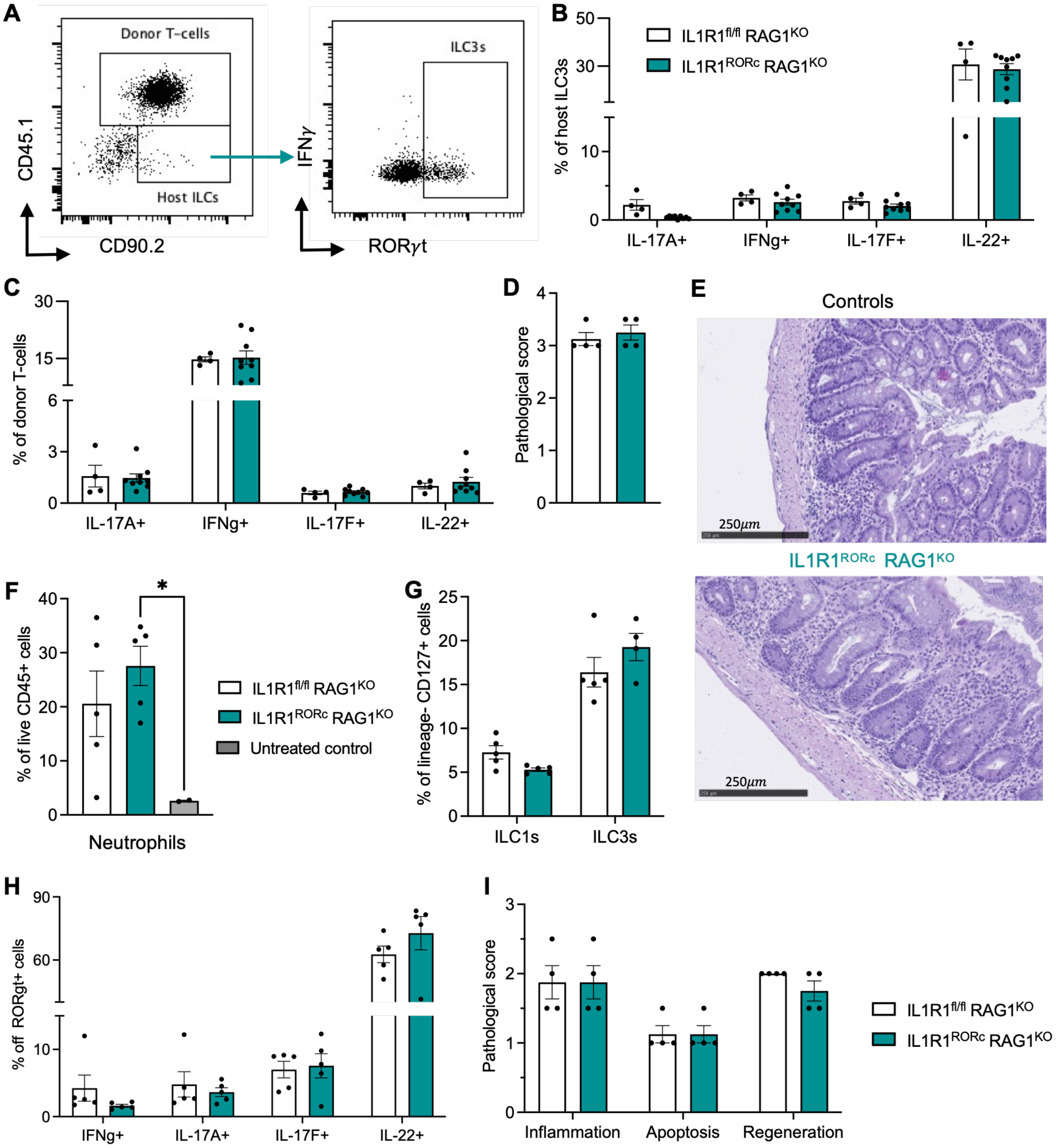


**Supplementary Figure 3:** Transfer colitis(A-E) and anti-CD40 colitis(F-I) were used to study the role of ILC3-derived GM-CSF in chronic and acute intestinal inflammation. (A) Gating strategy used for distinguishing host ILCs and donor T cells in the inflamed colon ofIL1R1$^{RORc}$ RAG1$^{KO}$ mice. The cells were pre-gated on live CD45$^{+}$ cells, and CD45.1$^{+}$ CD90.2$^{+}$ were identified as donor T cells, and CD45.1$^{-}$ CD90.2$^{+}$ cells were the host ILCs. Further, RORγt expression was used to identify ILC3s among the host ILCs. (B-H) Immune cells were isolated from the inflamed colonic-LP of in IL1R1$^{RORc}$ RAG1$^{KO}$ and IL1R1$^{fl/fl}$ RAG1$^{KO}$ mice at peak of disease. Frequency of proinflammatory cytokine producing ILC3s (B) and host T cells (C). The colon tissue was stained with H & E to quantify the disease pathology. (D) Immunopathological scoring revealed no difference between the groups. (E) Representative image of H & E staining of inflamed colonic tissue from

$IL1R1^{RORc}$ $RAG1^{KO}$ and their littermate controls showing similar inflammation in both groups. At the peak of inflammation (dpi 3) of anti-CD40 colitis, a strong increase was seen in the frequency of neutrophils between the anti-CD40 injected mice and non-injected controls reinforcing the efficacy of the disease model. Frequencies of ILC1s and ILC3s(G) and cytokine production by ILC3s(H) at the peak of disease show no difference between the two groups. (I) Histopathological scoring was done to quantify the inflammation, apoptosis, and regeneration during anti-CD40 colitis in $IL1R1^{RORc}$ $RAG1^{KO}$ and control mice. All experiments were repeated at least two times with at least n=4. Each symbol represents one mouse. Statistical significance was assessed using unpaired two-tailed student T-test or 2-way ANOVA. All values in the figures are represented as mean ± SEM, and p-values are denoted with significance thresholds: $p < 0.05$*, $p < 0.01$**, and $p < 0.001$***.

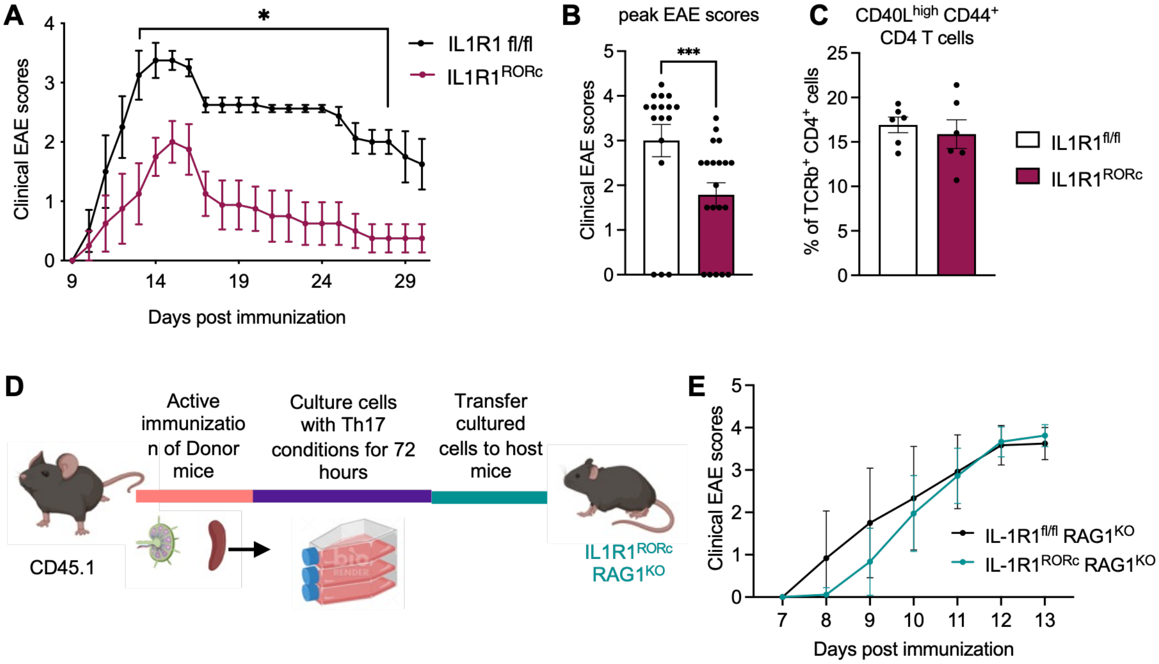


**Supplementary figure 4: Reduced ILC3 derived GM-CSF does not influence neuroinflammation.** To determine whether GM-CSF produced by ILC3s contributes to neuroinflammation, both $IL1R1^{RORc}$ $RAG1^{KO}$ and control $IL1R1^{fl/fl}$ $RAG1^{KO}$ mice were immunized with MOG-peptide to induce EAE. (A) Disease curve of active EAE in $IL1R1^{RORc}$ mice showing reduced clinical scores compared to littermate controls. (B) Peak EAE scores of $IL1R1^{RORc}$ mice and their littermate controls. (C) Frequencies of activated $CD40L^{high}$ $CD44^+$ infiltrating $CD4^+$ T cells in the CNS at peak of disease show no significant difference between the two groups. (D) Descriptive schematic of passive EAE used for inducing neuroinflammation in $IL1R1^{RORc}$ $RAG1^{KO}$ and control $IL1R1^{fl/fl}$ $RAG1^{KO}$ mice. (E) Disease curve of passive EAE curve in $IL1R1^{RORc}$ $RAG1^{KO}$, showing no differences compared to the disease scores of control mice. All experiments were repeated at least twice with at least n=3. Passive EAE was performed once with n=6-8. Each symbol represents one mouse. Statistical significance was determined using unpaired two-tailed student's t-test or 2-way ANOVA. Values in the figures are presented as mean ± SEM, and p-values are indicated with significance thresholds: $p < 0.05$*, $p < 0.01$**, and $p < 0.001$***.
